# MEG interference rejection with surface harmonics

**DOI:** 10.64898/2026.12.18.775153

**Authors:** Oiva Kylmä, Eemeli Luostarinen, Rasmus Zetter, Antti J. Mäkinen, Joonas Iivanainen

## Abstract

Magnetoencephalography (MEG) data are typically preprocessed using model-based interference-rejection techniques such as the signal-space separation (SSS) method. Traditionally, SSS has utilized vector spherical harmonics to construct the internal basis functions that represent the magnetic fields due to neural activity. However, this approach does not necessarily work for MEG sensor arrays based on optically pumped magnetometers (OPMs) that measure the field within close proximity to the head. This is because for a typical adult head, a single sphere cannot cover the entire brain without intersecting the OPM array. Here, we present a novel way to construct the internal basis functions for SSS. We model the internal basis using surface harmonics (SUH) that generalize the spherical-harmonics representation of the magnetic field to any surface. We demonstrate the SUH-based method both in simulations and with open-access MEG data. In simulation, SUHs improve the condition numbers of the SSS operators as compared to spherical and spheroidal harmonics. SUHs also allow a more compact representation of the magnetic field than spherical and spheroidal harmonics for most of the brain regions. The SUH method can be straightforwardly used with MEG data with a comparable performance to spherical and spheroidal harmonics. Altogether, SUH-method relaxes the geometrical constraints of the spherical and spheroidal harmonics with potential for improved interference rejection in any biomagnetic imaging modality.

## 1. Introduction

Magnetoencephalography (MEG) is a noninvasive neuroimaging technique in which the weak magnetic fields of the human brain are measured outside the head (Hämäläinen et al., 1993). MEG systems have traditionally employed cryogenic superconducting quantum interference device (SQUID) sensors that measure the neuromagnetic field at least about 2 cm from the head. The MEG field is currently undergoing transformation facilitated by the development of a novel quantum magnetometer. The optically pumped magnetometer (OPM) is a compact and light magnetic field sensor that can measure multiple components of the magnetic field within a few millimeters from the head (Budker and Romalis, 2007; Boto et al., 2022). As the OPMs measure the field closer to the brain than SQUIDs, they potentially enable better spatial resolution and higher information content (Iivanainen et al., 2017). Additionally, as OPM sensors are light and compact, they can be used to construct wearable sensor arrays that enable scanning without requiring participants to stay still in the scanner (Boto et al., 2018).

MEG signals are typically preprocessed with algorithms that suppress interference and noise in the data. Such algorithms can be data driven, based on models or they can combine both. Examples of data-driven interference rejection algorithms include the signal-space projection (Uusitalo and Ilmoniemi, 1997) and independent component analysis (Vigário et al., 2000) which subtract learned interference and noise patterns from the data. Signal-space separation (SSS) is a model-based interference-suppression technique that utilizes a geometrical model of the MEG measurement to divide the data to components that represent neural signals and external interference (Taulu and Kajola, 2005). SSS has been one of the ‘go-to’ preprocessing techniques for SQUID-based MEG and it has been implemented in analysis pipelines of both commercial SQUID-MEG vendors (MaxFilter software by MEGIN Oy, Finland) and the MEG community, e.g., MNE-BIDS-Pipeline (Jas et al., 2018) and FLUX (Ferrante et al., 2022).

Traditionally, SSS uses basis functions constructed using the vector-spherical harmonics (SPH) representation of the magnetic field. This approach requires fitting of a sphere around the head; the SPH components that diverge within the sphere are taken to represent the neural signals while those that diverge in the infinity are taken to represent interference. While this approach has worked with SQUID-MEG where the minimum distance between the sensor array and the head is at least 2 cm, the approach is not well suited for OPM-MEG where the sensors are within close proximity of the head. For OPM-MEG, a single sphere cannot cover the whole brain without intersecting the OPM sensor array in a representative adult head geometry. To address this problem, Tierney et al. (2024) proposed to use spheroidal harmonics by fitting a spheroid to the head geometry, while McPherson et al. (2025) proposed to fit multiple spheres and combining their SPH basis functions.

Here, we propose to use the surface harmonics (SUHs) to model the internal basis functions of SSS (Mäkinen et al., 2020). The SUH-presentation of the magnetic field can be understood as a generalization of the SPH and spheroidal representations to any surface. Thereby, the SUH method relaxes the geometrical constraints of the SPH and spheroidal methods by allowing to fit any surface between the neural sources and the sensors. We demonstrate the SUH-method for MEG interference rejection using simulations in a realistic geometry and open-access SQUID- and OPM-MEG datasets.

## 2. Theory

In this section, we first present the theoretical framework of the SSS method. We then introduce the SUH method and present how it can be implemented numerically.

### 2.1. Signal-space separation

In SSS, the MEG data are separated into internal and external components that originate within and outside of the MEG sensor helmet, respectively (Taulu and Kajola, 2005). The signal originating within the sensor helmet is taken to represent the neuromagnetic field and it is reconstructed as follows. First, the amplitudes of the internal and external components are estimated from the data. These amplitudes are then used to reconstruct the data only with the internal components effectively reducing external interference in the reconstructed data. Mathematically, the *N ×* 1 data vector **y** from *N* channels at any time instant is represented as

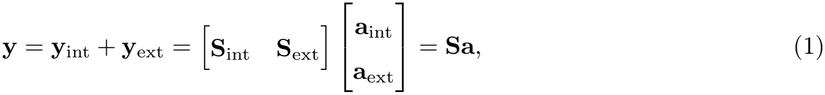

where **S**_int_ and **S**_ext_ are *N × M*_int_ and *N × M*_ext_ matrices representing the *M*_int_ internal and *M*_ext_ external components as seen by the sensor array, and **a**_int_ and **a**_ext_ are their amplitudes. In SSS, the component amplitudes are estimated using the pseudoinverse as

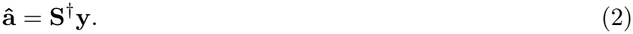

The data due to internal components only is then reconstructed as

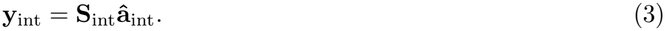

In the classical approach for SSS, the vector-spherical-harmonic functions (SPHs) are used to construct the basis sets for the internal and external components. In a current-free domain, the quasistatic magnetic field can be written as the gradient of a scalar potential

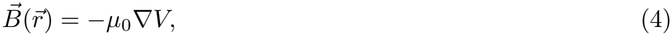

where *µ*_0_ is the permeability of free space. In turn, the magnetic scalar potential satisfies Laplace’s equation, which can be solved in spherical coordinates, giving (Arfken et al., 2011; Jackson, 1962)

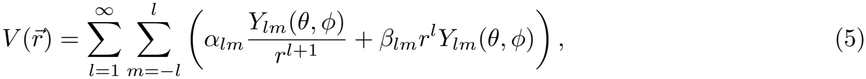

where (*r, θ, ϕ*) are the spherical coordinates, *Y*_*lm*_ are the spherical harmonics and *α*_*lm*_ and *β*_*lm*_ are their coefficients, and *l* and *m* are their degree and order, respectively. As the the terms with *Y*_*lm*_*/r*^*l*+1^ and *r*^*l*^*Y*_*lm*_ diverge towards the origin and infinity, they are taken to represent the neural signals and external interference, respectively. The corresponding solution for the magnetic field is (Hill, 1954)

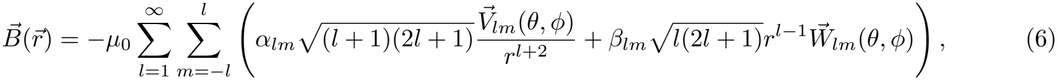

where 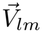 and 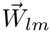 are the internal and external vector spherical harmonics, respectively.

While SSS with SPHs has been routinely used with SQUID-based MEG, its application with OPM-based on-scalp systems is complicated. For a typical adult head geometry, a sphere that would cover the brain would intersect with the OPM sensor array (McPherson et al., 2025). In this case, the SPH representation does not converge at the sensor locations that are within the sphere (Mäkinen et al., 2020). To address this problem, novel internal basis sets for SSS have been introduced such as the multi-origin SPH (McPherson et al., 2025) and spheroidal harmonics (Tierney et al., 2024). The former constructs the inner basis as a combination of multiple SPH sets with different origins while the latter considers spheroidal geometry instead of a spherical one.

### 2.2. Surface-harmonics representation of the magnetic field

Here, we introduce the surface-harmonic (SUH) representation of the magnetic field (Mäkinen et al., 2020; Zetter et al., 2020). The representation can be understood as a generalization of the inner basis set of the magnetic field to any surface instead of a spherical or spheroidal one. Fig. 1 gives an illustration of the SUH representation and compares it against the SPH representation.

**Figure 1:**
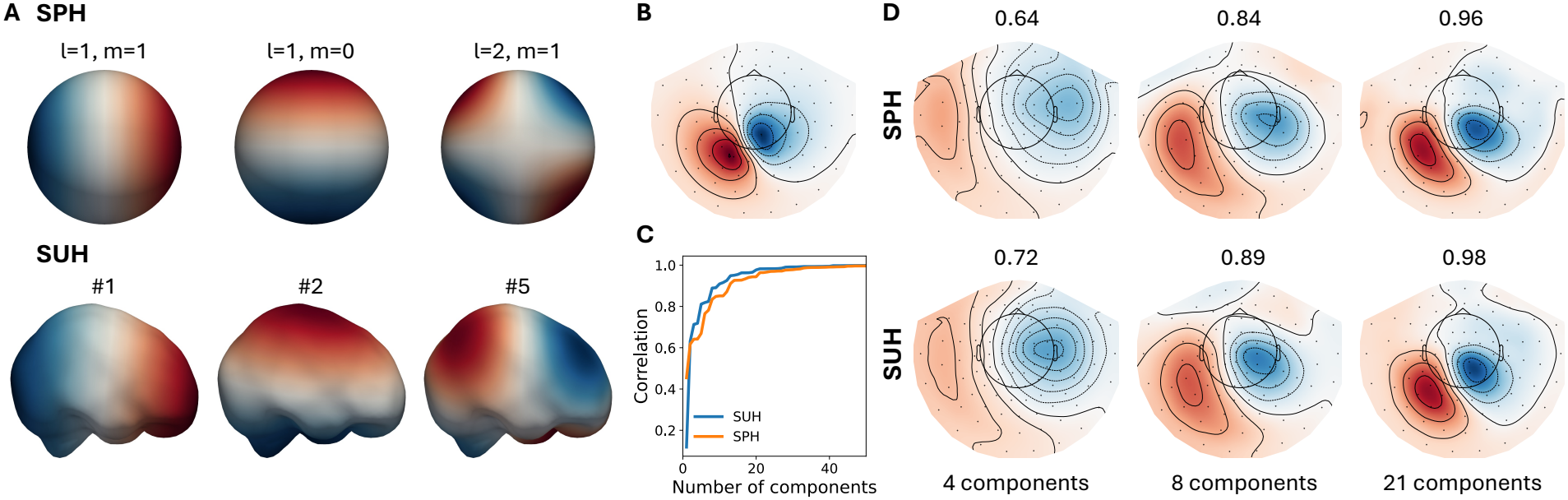
An illustration of the surface harmonics (SUH) representation of the magnetic field and its comparison to the spherical harmonics (SPH) representation. **A:** Examples of SPH components on a sphere and SUH components on a brain surface. **B:** Topographical map of a magnetic field due to a current source in the brain as seen by a 102-sensor SQUID magnetometer array. **C:** The correlation between the original field pattern in B and its representation with increasing number of SUH and SPH components. **D:** Topographical maps of the SPH and SUH representations of the magnetic field in panel B with four, eight or 21 components. The number on top of the topographic map gives the correlation value between that representation and the original field pattern.

Let us consider a surface current on an arbitrary surface. The surface current can be represented using the stream function as (Peeren, 2003)

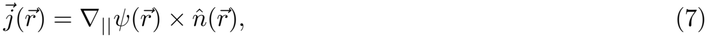

where 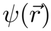 is the stream function at position 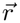 on the surface, 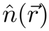 is the unit surface normal, and *∇*_||_ is the tangential gradient operator on the surface. The SUH basis for the surface current can be obtained by expanding the stream function 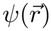 using the eigenfunctions *v*_*n*_ of the negative surface Laplacian (Mäkinen et al., 2020):

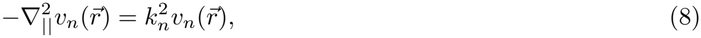

where the eigenvalues 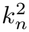 are the squared spatial frequencies of the eigenfunctions *v*_*n*_. Mathematically, *v*_*n*_ form a complete basis for square-integrable functions (L2 space) on the surface meaning that the expansion can be used to represent any well-behaving (in the L2 sense) surface current density on the surface (Chavel, 1984; Lévy, 2006). The representation of the surface current is then

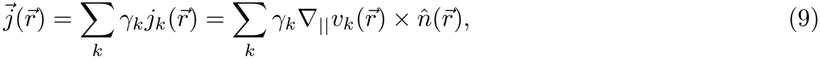

where *γ*_*k*_ is the coefficient of the surface harmonic.

The magnetic-field representation is obtained from the surface-harmonics current by the Biot-Savart law and summing over all the surface-harmonics components

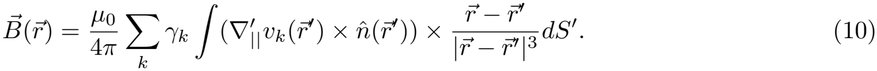

In Appendix A, we show that the SUH representation of the magnetic field corresponds to the SPH representation when the surface is taken to be the unit sphere.

The SUH decomposition of the surface current can be considered as an equivalent representation of the neuromagnetic field as any magnetic field in a current-free volume can be expressed with a stream function on a surface that encapsulates all the source currents (Mäkinen et al., 2020). For MEG interference applications with SSS in Equations (5) and (6), the SUH decomposition can be used for internal representation of the signal while for representing the interference the external SPH functions can be used.

### 2.3. Numerical implementation of the SUH representation

In this section, we briefly outline how the SUH representation of the magnetic field can be computed. The method is implemented in the bfieldtools Python software and the detailed description of the implementation can be found in Mäkinen et al. (2020) and Zetter et al. (2020). The surface to be used with the SUH decomposition is modeled using a triangle mesh. The software discretizes the stream function by approximating it as linear on each face of the triangle mesh. This is done by expanding the stream function using the so-called hat functions as:

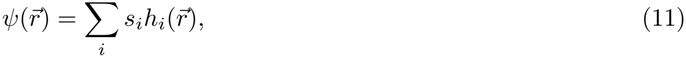

where 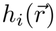 are the hat functions, which have a value of 1 at vertex *i* and 0 at all other vertices and *s*_*i*_ are their weights. Using this formalism, the magnetic field **B** at a set of *N*_P_ points maps linearly to *N*_V_ stream-function weights **s** as (Zetter et al., 2020)

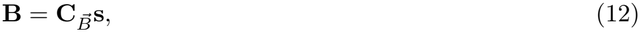

where 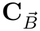 is the *N*_P_ *×* 3 *× N*_V_ magnetic-field-to-stream-function coupling matrix.

Using the formalism of the software, the eigenequation of the negative surface Laplacian (Eq. (8)) is discretized to (Mäkinen et al., 2020)

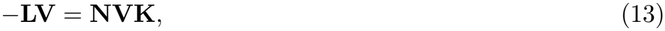

where **L** is the discretized surface Laplacian, **N** is a mass matrix taking into account the piecewise linear discretization of the mesh, **V** is a matrix containing the *N* eigenvectors or SUHs *v*_*n*_ and **K** is a diagonal matrix containing the eigenvalues or the squared spatial frequencies of SUHs 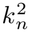. The discretized stream function **s** can then be represented using the SUHs as **s** = **Va**, where **a** is a vector of the SUH coefficients. The magnetic field can be calculated directly using the SUH coefficients as

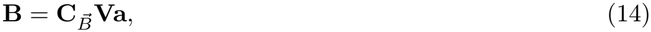

which is the discretized form of Eq. (10).

The obtained SUHs can be straightforwardly used with SSS. In principle, the magnetic-field component of each SUH (Eq. (14)) along the sensitive axis of each MEG channel is computed. The vectors corresponding to the *M* SUHs at *N* MEG channels are then organized into a *N × M* matrix, which gives the internal SSS operator matrix **S**_int_.

## 3. Methods

In this section, we present the methods that we use to demonstrate and evaluate the SUH-method using both simulations and data. We compare the results obtained with the SUH representation with those obtained with SPH and spheroidal harmonics for both OPM and SQUID sensor arrays.

The study involves secondary analysis of previously collected, publicly available MEG datasets. No new data were collected from human participants, and no direct interaction with participants took place. All datasets were accessed and used in accordance with their respective data-sharing policies and licensing conditions.

### 3.1. Simulations

Using simulations with a realistic model of an adult head including both the cortex and the cerebellum, we quantified how many basis functions are needed with different representations to achieve a high correlation with the original magnetic field pattern as measured by the sensor arrays. Additionally, we calculated the condition numbers of SSS operators constructed with different basis sets and quantified the correlations between the internal and external subspaces. Fig. 2A shows the geometry used in the simulations.

**Figure 2:**
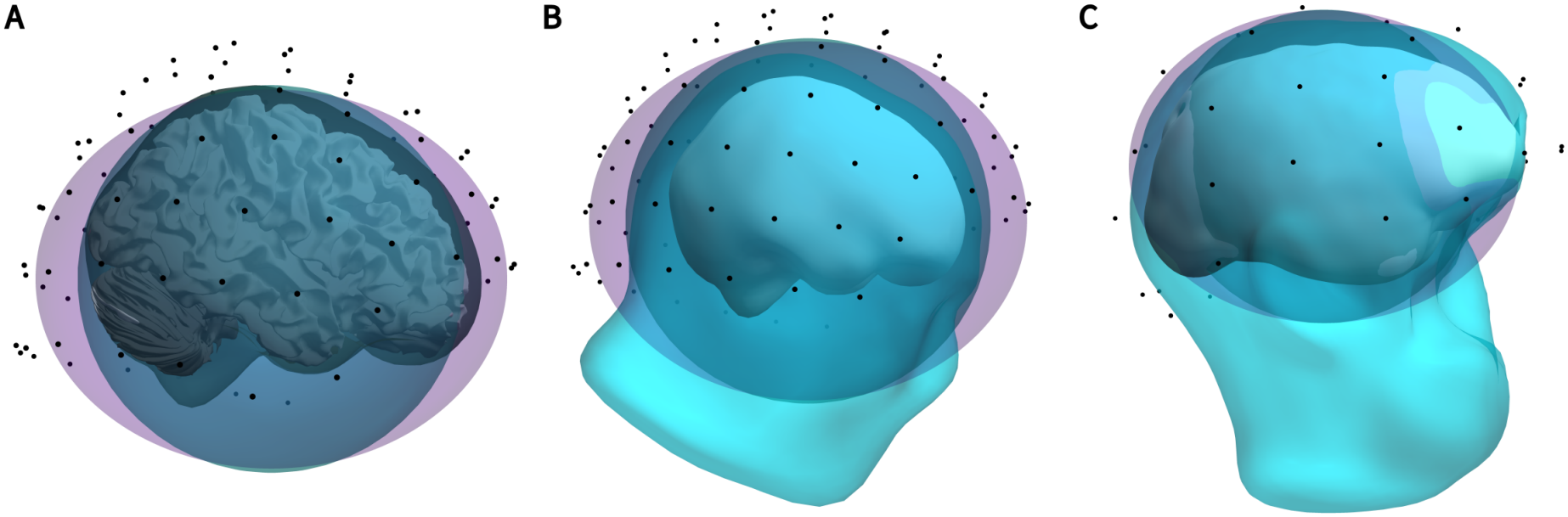
The geometries that were used in the analysis. **A:** The geometry used in the simulations. The surfaces from inside out are the surfaces for the source space (cortex and the cerebellum), the inner skull used for generating the surface harmonics, the fitted sphere and spheroid, respectively. The dots show the locations of the 102 OPM sensors. The anatomy is from the MNE-sample data set. **B:** The geometry for analyzing the MNE-sample SQUID dataset. The surfaces to generate the components for the SSS operator are shown in addition to the head surface. The dots show the SQUID sensor locations. **C:** The geometry for analyzing the UCL OPM-MEG dataset shown similarly as in panel B.

#### Anatomical models

We use the anatomical model from the MNE-sample subject from the MNE-Python software (Gramfort et al., 2014). MRI data for this subject were acquired with a Siemens 1.5-T Sonata scanner using an MPRAGE sequence. Additionally, we use the high-resolution geometric model of the cerebellum (Sereno et al., 2020), which is morphed to the anatomy of the MNE-sample subject using the CereMegBellum (CMB) package (Samuelsson et al., 2026b,a). The primary current distributions in both the cortex and cerebellum are discretized using the MNE Python software to 166,833 and 45,116 current dipoles, respectively. In each source location, the current dipole is assumed to be oriented normal to the local cortical or cerebellar surface. The anatomical geometry is the same as used in Roos et al. (2026).

#### Sensor arrays

We modeled three different sensor arrays: a 102-sensor SQUID magnetometer array by MEGIN Oy, Espoo, Finland (mSQUID), a 102-sensor single-axis OPM array measuring the field component normal to the subject’s head surface (nOPM), and a corresponding 102-sensor triaxial OPM array (triOPM). TriOPM array measures all three orthogonal components of the magnetic field and it has three times more channels than mSQUID and nOPM. The positions of the SQUID sensors with respect to the subject’s anatomy are taken as in the dataset representing the sensor positions in an MEG experiment. OPM sensor positions are obtained by projecting the SQUID sensors towards the head so that their average distance to the head is about 6 mm. The OPM sensor was modeled as a point magnetometer, while SQUIDs were modeled as in the MNE software.

#### Forward models

Forward models representing the linear mapping from the *N* source amplitudes to the *M* sensor readings were constructed using the MNE-Python software with a three-layer boundary element model of the head. The model comprised the surfaces for the inner and outer skull as well as the skin. Each surface comprised 2,562 vertices. The conductivities for the three compartments divided by the surfaces were set as 0.3, 0.3/50 and 0.3 S/m from the inside to the outside. Sources located outside the inner skull surface or within 3.0 mm of it were excluded from the analysis, consistent with the default settings in the MNE software.

#### Construction of the basis functions and SSS operators

We used the bfieldtools software to construct the SUH basis using the triangle mesh of the inner-skull surface. The origin of the SPH basis was determined by fitting a sphere to the head shape using the MNE-Python function `mne.bem.fit_sphere_to_headshape()`. The SPH basis with the obtained origin was constructed using bfieldtools. To construct the spheroidal harmonics, we used the methods implemented in the SPM-software package (Zeidman et al., 2025). To find the major and minor axes and corresponding radii of the spheroid, we fitted the largest possible spheroid around the head that did not intersect the sensor array. The same origin was assumed for the spheroid as for the sphere. Fig. 2 shows the different surfaces used in the basis-function construction in addition to the sensor arrays. To construct the external basis functions for each model, we used the external SPH functions. The columns of the SSS matrices of each sensor array and basis-function model (**S** in Eq. (1)) were normalized to unit norm.

#### Evaluation

To evaluate the different methods, we investigated how many components are needed in each of them to represent the magnetic fields due to cortical and cerebellar sources. For this purpose, we represented the magnetic fields as measured by the different sensor arrays using an increasing number of basis functions and calculated the correlation between the representation and the original magnetic-field pattern. For each source, we calculated how many components are needed with different methods to achieve a correlation of 0.95 with the original pattern (*N*_95_). For this metric, smaller values are preferable as they indicate that fewer components can be used to represent the magnetic field. In other words, smaller *N*_95_ indicates that the model compresses the magnetic-field representation. To contrast the component numbers required by the different methods, we subtract their *N*_95_ values to obtain the differential Δ*N*_95_.

We also computed the condition number and singular value spectrum of the SSS operator when it is constructed using different internal basis functions. Additionally, we quantified the subspace angles between the external **S**_ext_ and internal **S**_int_ subspaces (Knyazev and Argentati, 2002). We report the cosines of the subspace angles which we define as the cosine similarity between the subspaces. The cosine similarity essentially quantifies how separable the internal and external components are. While *N*_95_ quantifies how many components are needed to represent the magnetic fields of certain sources, the condition number and the cosine similarities do not assume any source model; they are only function of the sensor array and the basis functions to construct the SSS operator. For the purposes of these computations, we constructed SSS operators for the three sensor arrays by expanding the internal basis to 80 SPH, spheroidal or SUH components corresponding to a spherical-harmonics order of *l* = 8. To model the external basis, we used SPH functions with all the methods up to an order of *l* = 3 corresponding to 15 components. Similar expansion orders have been used, e.g., by McPherson et al. (2025).

### 3.2. Application on data

We demonstrate the SUH method using two open-source MEG datasets. The first dataset is the sample dataset from the MNE software that was measured using a conventional SQUID-based MEG system (MEGIN Oy, Espoo, Finland) (Gramfort et al., 2014). In the first dataset, checkerboard patterns were presented to a participant’s left and right visual fields. The checkerboard presentations were interspersed by tones to participant’s left and right ears. The dataset thereby contains both visual and auditory responses. The second dataset is the UCL OPM auditory dataset (Seymour et al., 2022) that is also made openly available through the MNE software. In this second dataset, auditory tones were presented to a participant that performed natural movements of the head whilst wearing an OPM sensor array comprising 43 dual-axis OPM sensors (86 channels; QZFM Gen-2; QuSpin Inc.). For both datasets, we also present the results for SSS using SPHs and spheroidal harmonics. Fig. 2 shows the applied geometries for the two datasets.

#### MNE-sample dataset

The basis functions for the SSS operator were constructed similarly as in the simulations with this head model. For SUH, we used the inner-skull surface. For SPH, we fitted a sphere to the head using the MNE-Python function `mne.bem.fit_sphere_to_headshape()`. For spheroidal harmonics, the same sphere center was used and the largest possible spheroid that did not intersect the sensors was fitted. Please note, as in this dataset only SQUID sensors are used, the spheroid is larger than in the simulations that also included OPMs. The SSS operators included 48 internal components (corresponding to *l* = 6) and 15 external components (*l* = 3). The amplitudes of the internal and external components were then estimated using the pseudoinverse and the data were reconstructed using only the internal components. We then evaluate the effect of the SSS reconstruction on the broadband amplitude-spectral densities (ASDs) of the sensor data as well as on the evoked responses and their source estimates. We only use the data from the 102 SQUID magnetometers in the analysis.

For the evoked-response analysis, we used the MNE-Python software. The data have an acquisition high-pass filter of 0.1 Hz. We additionally apply a lowpass filter at 40 Hz, and 4-Hz wide notch filters at 60 Hz and its harmonics up to 240 Hz. The data were then epoched *−*0.1 and 0.5 s around the stimulus onsets. The evoked responses were obtained by averaging over the individual epochs. The following numbers of trials were averaged for each stimulus condition: left auditory: 72; right auditory: 72; left visual: 73; right visual: 71.

Source estimation of the evoked responses was performed with dynamic statistical parametric mapping (dSPM) using a forward model constructed with a three-layer BEM model with conductivities of 0.3, 0.3/50, 0.3 S/m for the brain, skull and skin compartments, respectively (Dale et al., 2000). Loose constraint on the source orientation was assumed by using a set of three orthogonally oriented sources at 8,193 cortical source locations. The noise covariance matrices for each method were estimated from the epoch baselines (*−*0.1–0 s) using `mne.compute_covariance()` with a parameter list `(“shrunk”, “empirical”)`. The regularization parameter in the inverse operator was set as *λ*^2^ = 1*/*SNR^2^ = 1*/*9.

To quantify the source estimates obtained with the different methods, we investigated their maximum dSPM values as a function of time in cortical parcels which reflect the early cortical response components. For the auditory responses, we investigated the maximum dSPM values in the left and right transversetemporal parcels by the Freesurfer’s Desikan-Killiany Atlas (Desikan et al., 2006). For visual responses, we investigated the left and right pericalcarine parcels.

#### UCL-OPM Auditory dataset

We constructed the SSS basis functions up to 48 and 15 internal and external components, respectively, as with the MNE-sample dataset. As this participant does not have a proper head surface available in the data set (Fig. 2C), we only use the inner-skull surface in the analysis. Thereby, for SPH, sphere was fitted using the MNE software to the inner-skull surface. SUHs were constructed with the inner-skull surface. Spheroidal harmonics were constructed by fitting a maximum spheroid using the same origin as with SPH.

The data were resampled from 6 kHz to 1 kHz and subsequently bandpass filtered to 0.1–40 Hz. 4-Hz-wide notch filters were applied at 50 Hz and its harmonics up to 250 Hz. Data were epoched around *−*0.1–0.4 stimulus onset and 572 trials were averaged. One-layer BEM model utilizing the inner skull surface (brain conductivity of 0.3 S/m) was used to construct the forward model. The noise covariance matrices were estimated from the epoch baselines. Again, dSPM was used to estimate the source time courses with a loose orientation constraint for 8,196 source locations. The regularization parameter of the inverse operator was set as *λ*^2^ = 1*/*9. Similarly as with the MNE-sample dataset, we examined the maximum dSPM values in the left and right transversetemporal parcels.

## 4. Results

### 4.1. Representation of the neuromagnetic field with surface harmonics

Fig. 3 shows the correlations (as averaged over the sources) between the field representations and the original field pattern as a function of the number of basis functions in the representation. The average correlations are similar across the methods. For nOPM, SUH yields slightly larger average correlations at the same component number than SPH and Spheroid for cortical sources. For triOPM, SPH yields slightly larger average correlations than SUH at low component numbers for cortical sources but the difference gets smaller at larger component numbers. Both SUH and SPH yield higher average correlations than Spheroid for triOPM and cortical sources. For triOPM, SUH yields the lowest average correlations for the cerebellar sources; however, please note that the correlations are averaged across all sources and they also include the deep cerebellar sources.

**Figure 3:**
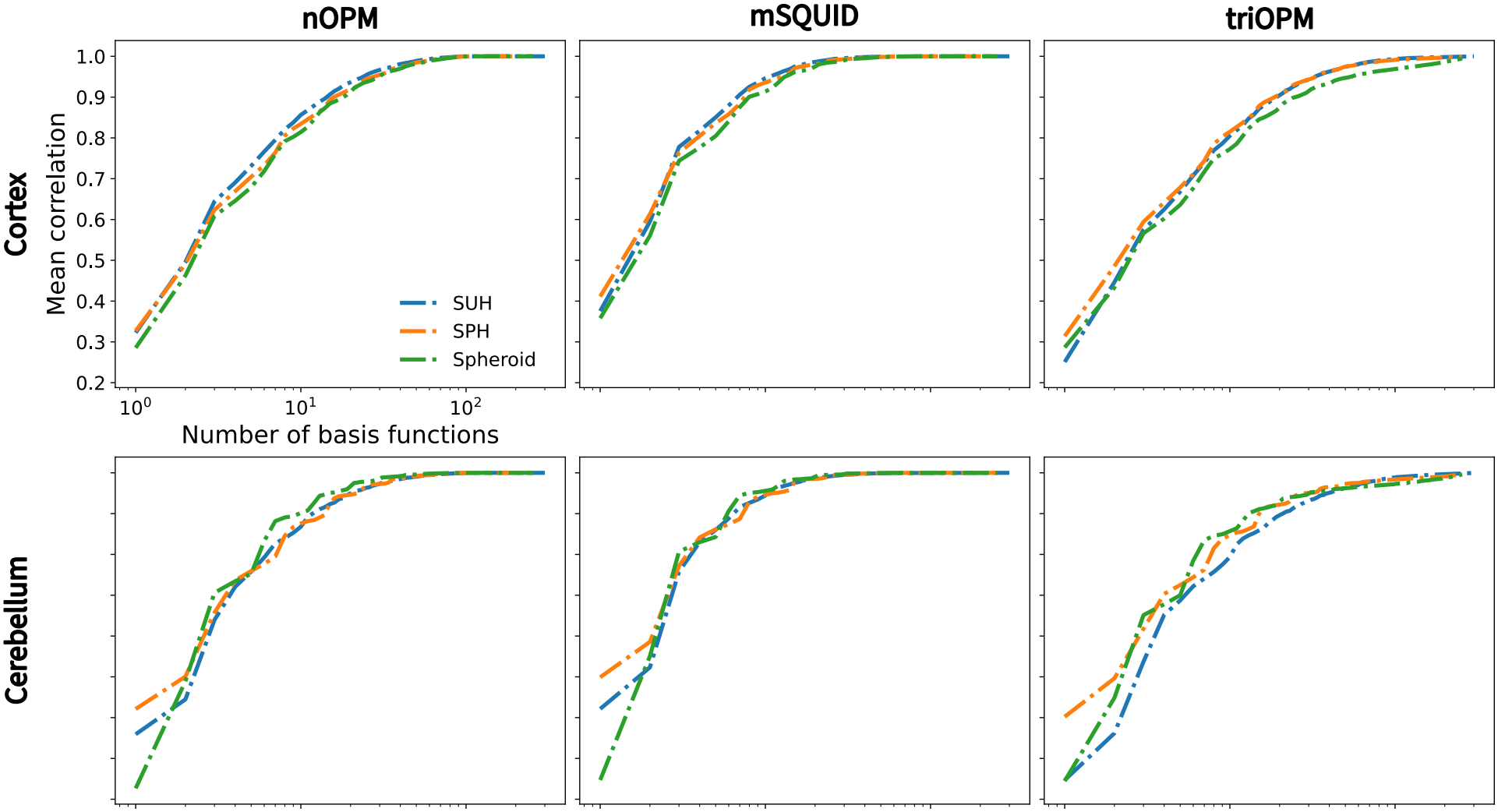
The mean correlation between the original field pattern and its representation with increasing number of surface (SUH), spherical (SPH) or spheroidal harmonics. The rows show the correlations for the cortex and the cerebellum separately. The correlations are averaged over the cortical and cerebellar sources separately. Each column shows the correlation for a modeled sensor array (nOPM: 102-magnetometer OPM array measuring the normal field component; mSQUID: 102-magnetometer SQUID array; triOPM: 102-sensor (306-channel) triaxial OPM array measuring all three orthogonal components of the magnetic field).

Fig. 4 shows the spatial distributions of Δ*N*_95_ values. Comparing Δ*N*_95_ between SPH and SUH representations across the arrays shows that SUH yields lower component numbers for the frontal and occipital cortex, while the opposite holds true for the temporal cortex. The distributions of the differential Δ*N*_95_ between SUH and SPH across the sensor arrays look similar, but the contrast increases from mSQUID to nOPM to triOPM. For cortical sources, the standard deviations of Δ*N*_95_ between SPH and SUH are 8.8, 3.8 and 17.4 for nOPM, mSQUID and triOPM, respectively. For cerebellar sources the corresponding values are 5.2, 2.6, and 32.4, respectively. The average values of Δ*N*_95_ between SPH and SUH are 3.3, 1.3 and 0.1 for the cortex and 0.25, 0.4, and -3.5 for the cerebellum (nOPM, mSQUID, and triOPM).

**Figure 4:**
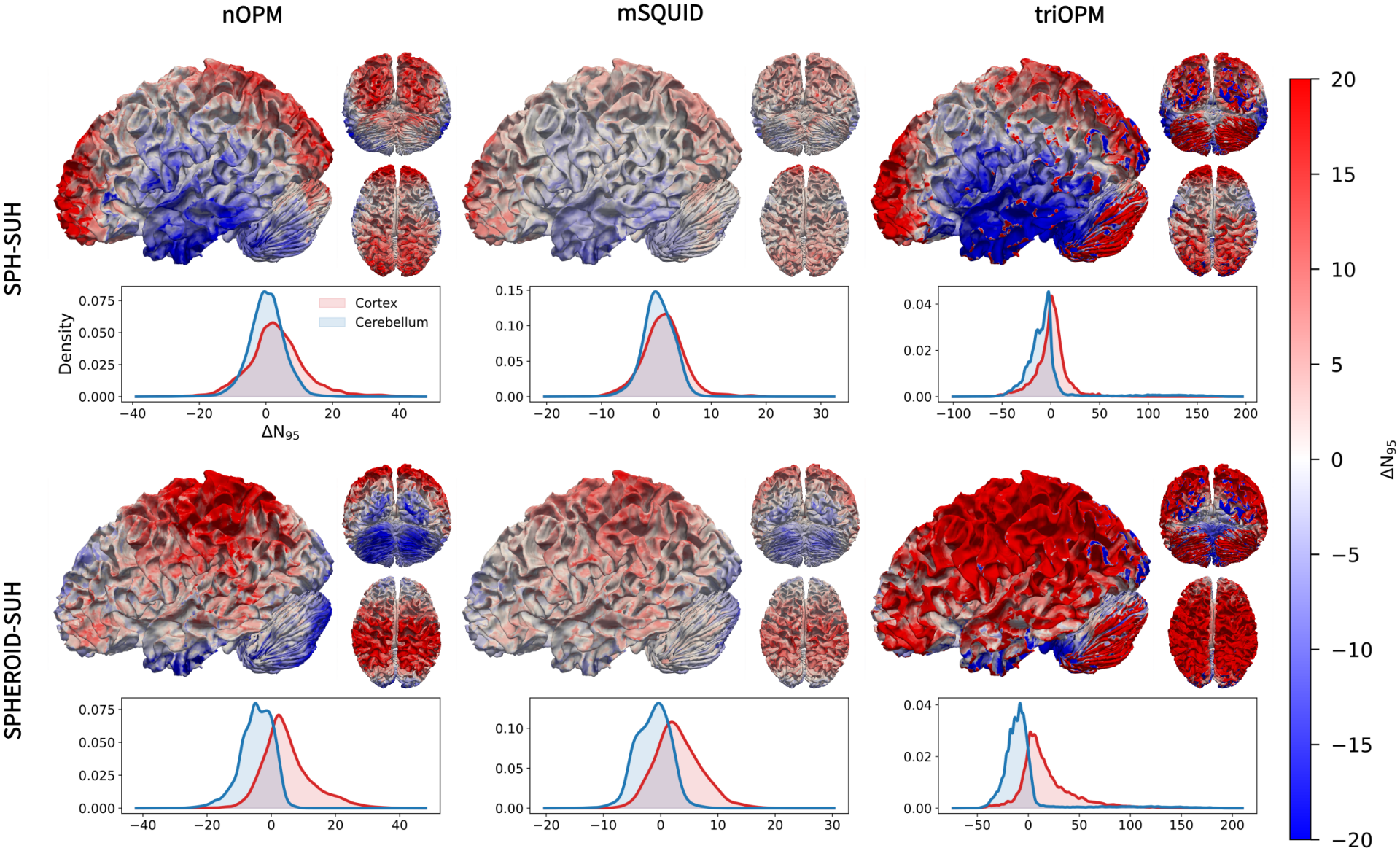
Spatial distributions and density plots of the differential Δ*N*_95_ values. *N*_95_ is defined as the number of components in the SUH, SPH or Spheroid representations of the magnetic field that yield 0.95 correlation between the representation and the original field pattern. Positive values of Δ*N*_95_ indicate that fewer SUH components than SPH or Spheroid components are needed to achieve a correlation of 0.95. The density plots below the brain plots illustrate the distributions of Δ*N*_95_ for the cortex and the cerebellum separately.

Comparison of Δ*N*_95_ between Spheroid and SUH representations shows that for nOPM and mSQUID, SUH yields lower component numbers for sources in the parietal lobe. The converse holds true for occipital and cerebellar sources and for some sources in the frontal and anterior temporal lobes. For triOPM, SUH yields lower component numbers than Spheroid for most of the superficial sources in both cortex and cerebellum. The standard deviations of Δ*N*_95_ are 7.9, 4.0 and 26.9 for cortical sources, and 5.0, 2.8 and 32.1 for cerebellar sources (nOPM, mSQUID and triOPM, respectively). The average values of Δ*N*_95_ between Spheroid and SUH are 5.0, 3.1 and 18.0 for the cortex and -4.6, -1.3, and -3.6 for the cerebellum (nOPM, mSQUID, triOPM).

### 4.2. Conditioning of the SSS operator

Table 1 shows the condition numbers for the SSS operators of the arrays constructed using different basis functions. The table reveals some trends in the condition numbers. Looking at a sensor array (row of the table), SUH yields lower condition number than SPH or Spheroid, while Spheroid yields lower condition number than SPH. Looking at a method to construct the SSS operator (table column), triOPM gives lower condition number than nOPM or mSQUID, while nOPM gives lower condition number than mSQUID. When the external basis is also modeled in the SSS operator, the condition number of nOPM and mSQUID gets multiplied by a factor of approximately 2–3, while the condition number of triOPM only increases moderately.

**Table 1:** Condition numbers of the SSS operators constructed using different basis functions. The columns SUH, SPH and Spheroid refer to SSS operators that only contain the internal bases up to 80 components (corresponding to a spherical harmonics degree *l* = 8). The columns with a slash (/) in their title contain both the internal basis (*l* = 8) and the external basis that is modeled with 15 SPH components (*l* = 3). SUH: surface harmonics; SPH: spherical harmonics; Spheroid: spheroidal harmonics. nOPM: 102-magnetometer OPM array measuring the normal field component; mSQUID: 102-magnetometer SQUID array; triOPM: 102-sensor (306-channel) triaxial OPM array measuring all three orthogonal components of the magnetic field.

|  | SUH | SPH | Spheroid | SUH / SPH | SPH / SPH | Spheroid / SPH |
|---|---|---|---|---|---|---|
| nOPM | 839 | 2384 | 1249 | 1945 | 6195 | 2893 |
| mSQUID | 1721 | 5606 | 6402 | 5768 | 17740 | 14360 |
| triOPM | 50 | 105 | 76 | 61 | 156 | 103 |

Fig. 5A shows the singular value spectra of the SSS operators containing internal and external basis models. Across all sensor arrays, the singular values of the SSS operators constructed using SUH, SPH and Spheroid initially overlap, but at higher component indices the SUH-based operator yields higher singular values. The spectra also show that nOPM and mSQUID have a decay structure with two elbows, where the slope changes, while that of triOPM only has a structure with a single elbow. Fig. 5B shows the cosine similarities between the internal and external subspaces of the SSS operator. For nOPM and mSQUID, the cosine similarities are very close to unity regardless of the basis function used to construct the operator. For triOPM, the cosine similarities are improved with median values of 0.3, 0.3 and 0.38, for SUH, SPH and Spheroid, respectively.

**Figure 5:**
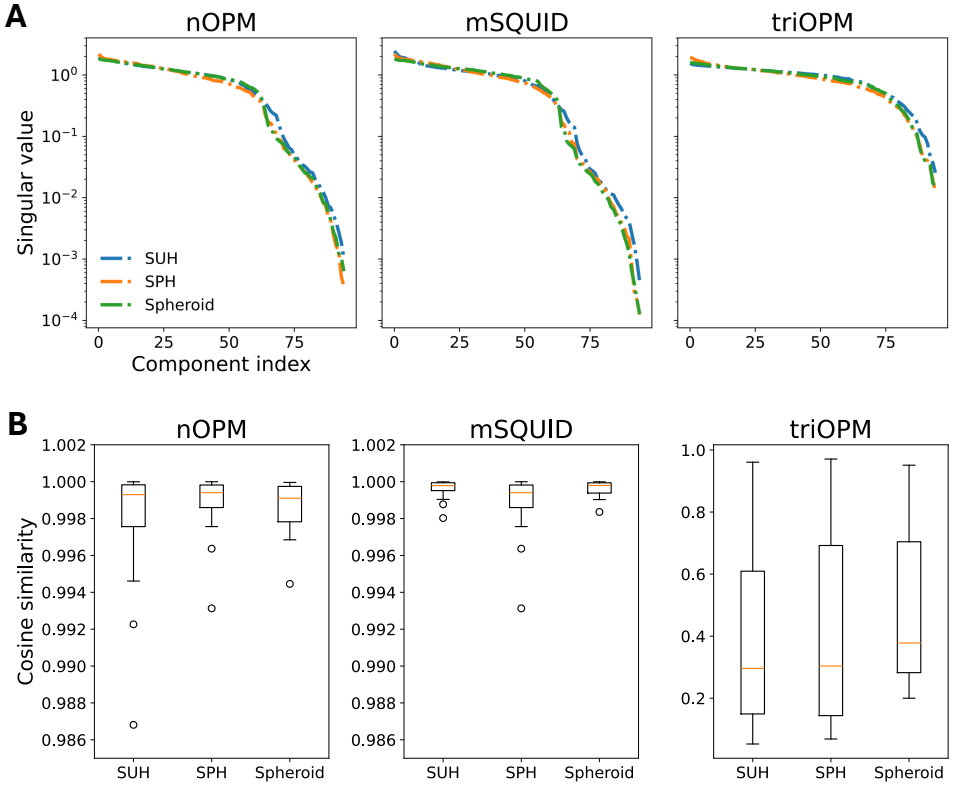
The singular values and subspace cosine similarities of the SSS operators constructed using different basis functions. **A:** The singular values of the SSS operators constructed with surface (SUH), spherical (SPH) and spheroidal harmonics. The internal bases of the SSS operators representing neural activity comprise 80 components (corresponding to a spherical harmonics degree *l* = 8), and the external bases have 15 SPH components (*l* = 3). **B:** Boxplots of the cosine similarities between the internal and external subspaces of the SSS operators. Please note that the y-axis limits for triOPM are different than for nOPM and mSQUID. nOPM: 102-magnetometer OPM array measuring the normal field component; mSQUID: 102-magnetometer SQUID array; triOPM: 102-sensor (306-channel) triaxial OPM array measuring all three orthogonal components of the magnetic field.

### 4.3. Application to the MNE-sample dataset

The condition numbers of the constructed SSS operators for the MNE-sample dataset were 418, 456 and 501 for SUH, SPH and Spheroid, respectively. Fig. 6 shows the ASDs of the raw and SSS-filtered data using the different methods. The raw data contain a lot of interference peaks at several frequencies between 20 and 100 Hz. The SSS filtering removes these peaks while simultaneously it increases the white noise level. The results between the different methods (SUH, SPH and Spheroid) are similar.

**Figure 6:**
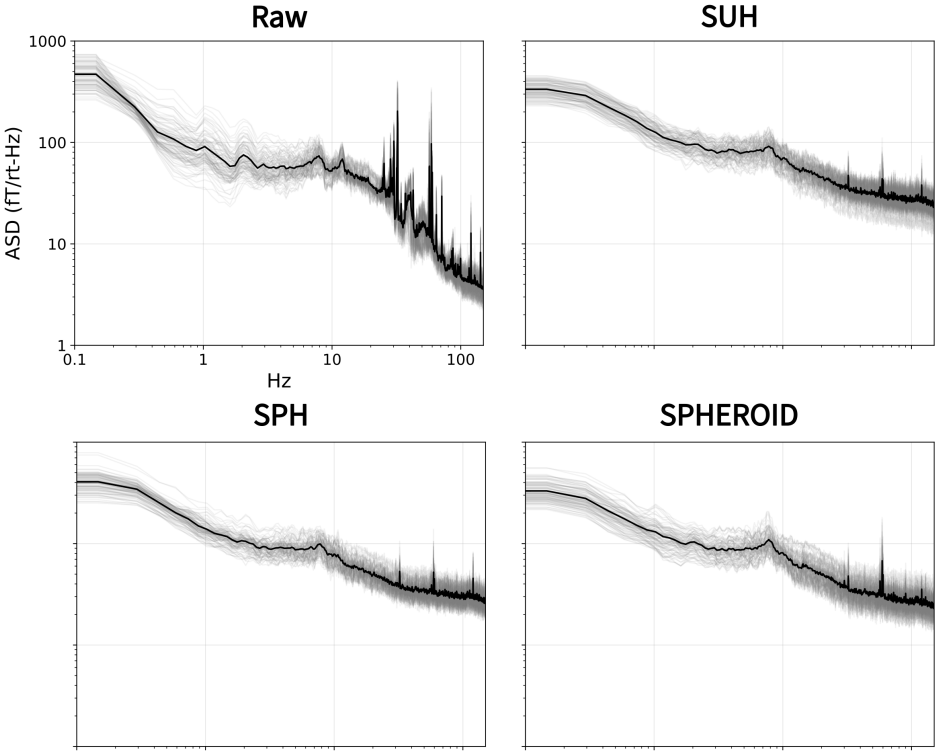
The amplitude-spectral densities (ASDs) of the MNE-sample data. The different panels show the ASDs of the raw and SSS-filtered data using different internal basis functions (SUH, SPH, and Spheroid). The gray lines show the ASDs of individual sensors, while the black lines are the averages across the sensors.

The evoked responses and their source estimates to left-ear auditory stimulation are shown in Fig. 7. The corresponding results for the other stimuli are shown in the supplementary material. The raw and SSS-filtered data all show clear evoked responses to the stimulation. The response time courses and amplitudes are somewhat different across the methods. All topographic maps of the responses at 80 ms post stimulus onset show two dipolar field patterns at both hemispheres. For Spheroid, the dipolar field patterns are not as clear as for raw, SUH and SPH. SUH also shows some frontal magnetic fields. The source estimates at 80 ms post stimulus onset localize to the participant’s right hemisphere.

**Figure 7:**
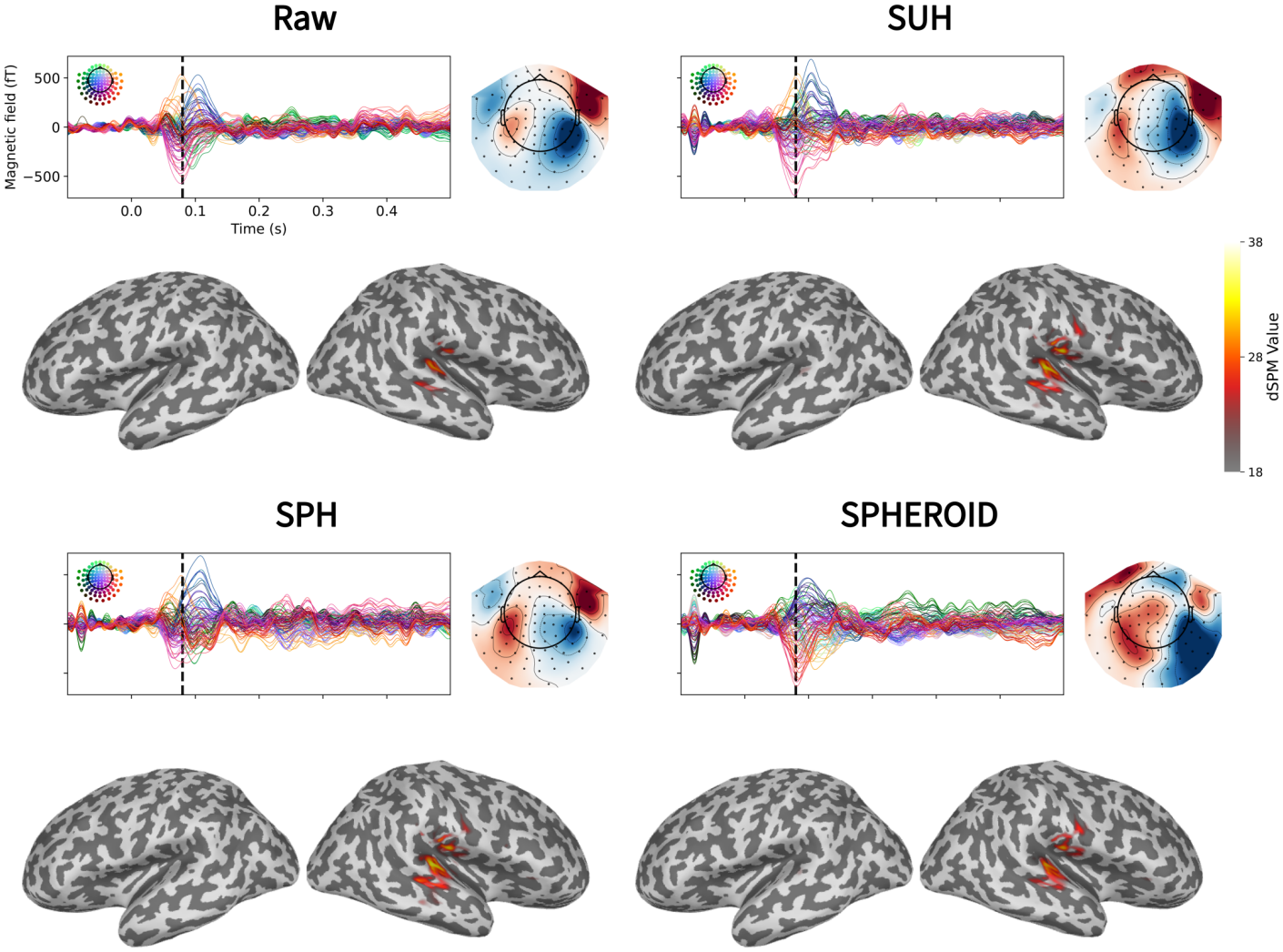
The evoked responses to left-ear auditory stimulation and their source estimates of the MNE-sample dataset. The results are shown for minimally processed data (raw) and for data that were SSS-filtered using different internal basis functions (SUH, SPH and Spheroid). Butterfly plots show the evoked responses across the sensors, while the topographic plots show the field pattern at the time instant (80 ms post stimulus onset) highlighted with vertical lines in the butterfly plots. The source estimates of the evoked responses at the indicated time instant are also shown. The colorbar scales for the evoked responses and the source estimates are shared across the four panels.

Fig. 8 shows the maximum dSPM values at the cortical parcels that reflect the early activation components. For left- and right-ear auditory stimulation, the earliest responses show up at the right and left transversetemporal parcels, respectively. For left and right visual field stimulation, the largest dSPM values are obtained for the right and left pericalcarine parcels, respectively. For left-ear auditory stimulation, dSPM valuer are larger for SUH and SPH processed data as compared to raw and Spheroid-processed data. For right-ear auditory stimulation, Spheroid-processed data shows the smallest dSPM values. For left- and right-visual-field stimulation, raw and Spheroid show larger dSPM values than SUH and SPH for the early response components.

**Figure 8:**
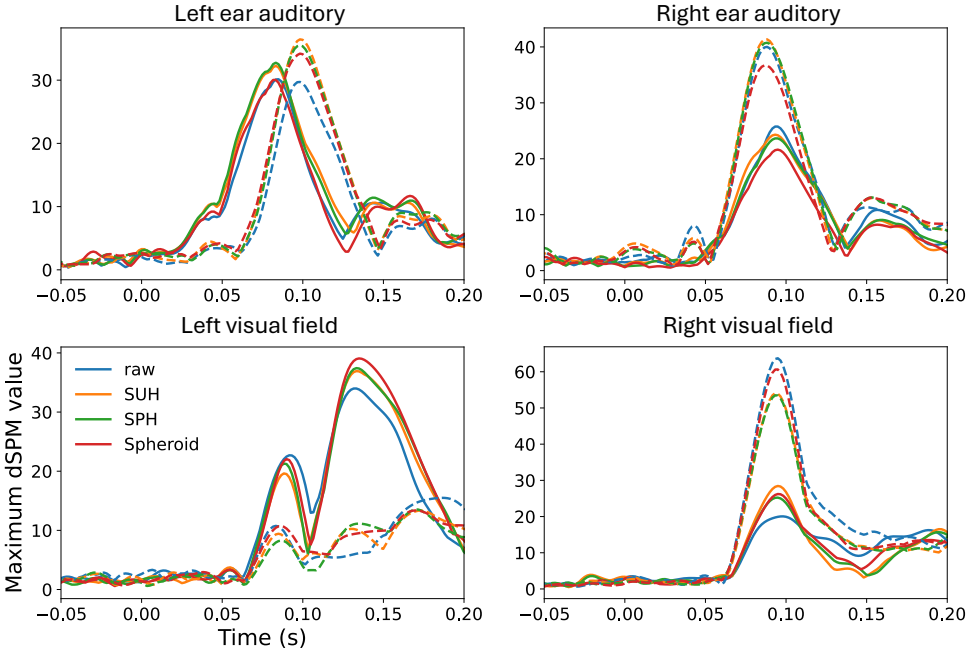
Maximum dSPM values as a function of time within cortical parcels for the MNE-sample data. Sources were estimated using dSPM for data that was minimally preprocessed (raw) or SSS-filtered using SUH, SPH or Spheroid internal basis functions. For auditory stimulation, the maximum dSPM values are shown for right (solid lines) and left (dashed lines) transversetemporal parcels. For visual stimulation, the values are shown for left and right pericalcarine parcels.

### 4.3. Application to the UCL-OPM dataset

The condition numbers of the SSS operators for the UCL-OPM dataset were 52.1, 79.2 and 52.5 for SUH, SPH and Spheroid, respectively. Fig. 9 shows the ASDs of the raw and SSS-filtered data with different methods. The results obtained with the different methods are similar. The low-frequency shielding factors (as averaged over the sensors) are 19, 21 and 17 dB for SUH, SPH and Spheroid, respectively, while at 50 Hz they are 16, 14 and 15 dB, respectively. SSS filtering also removes peaks around 10–20 Hz with a shielding factor of about 9 dB regardless of the method.

**Figure 9:**
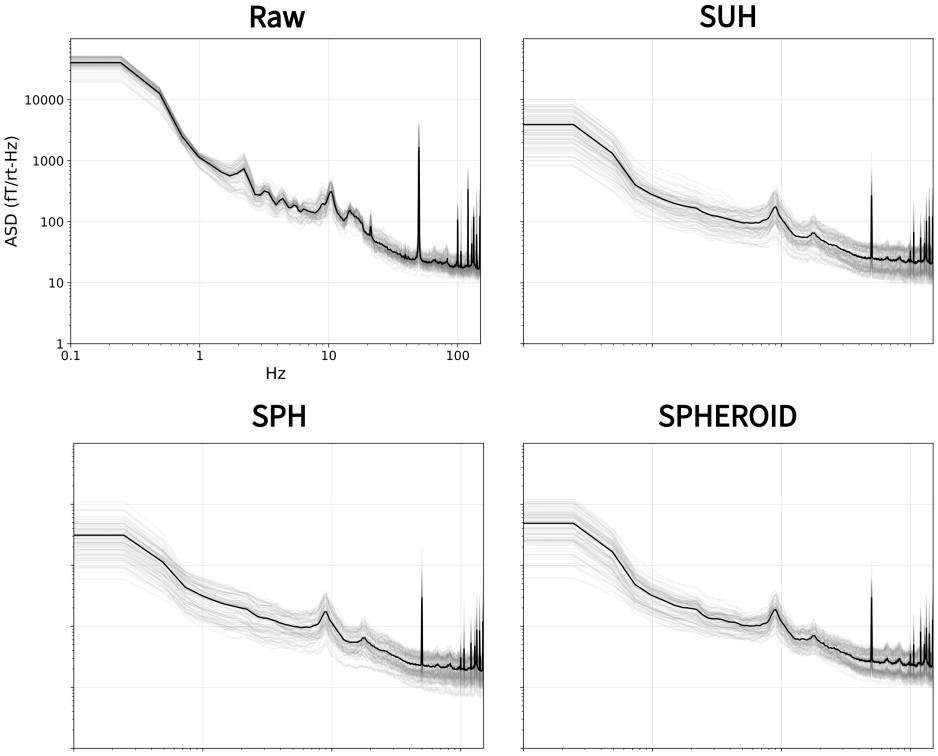
The amplitude-spectral densities (ASDs) of the UCL-OPM data. The different panels show the ASDs of the raw and SSS-filtered data using different internal basis functions (SUH, SPH, and Spheroid). The gray lines show the ASDs of individual sensors, while the black lines are the averages across the sensors.

Fig. 10 shows the evoked responses and their source estimates of the raw and SSS-filtered UCL OPM data. The topographic maps of the evoked response at 90 ms after stimulus onset show field patterns with dipoles on both hemispheres. The evoked-field amplitudes are larger for Spheroid than for raw, SUH and SPH. The source estimates localize near both left and right transversetemporal cortices.

**Figure 10:**
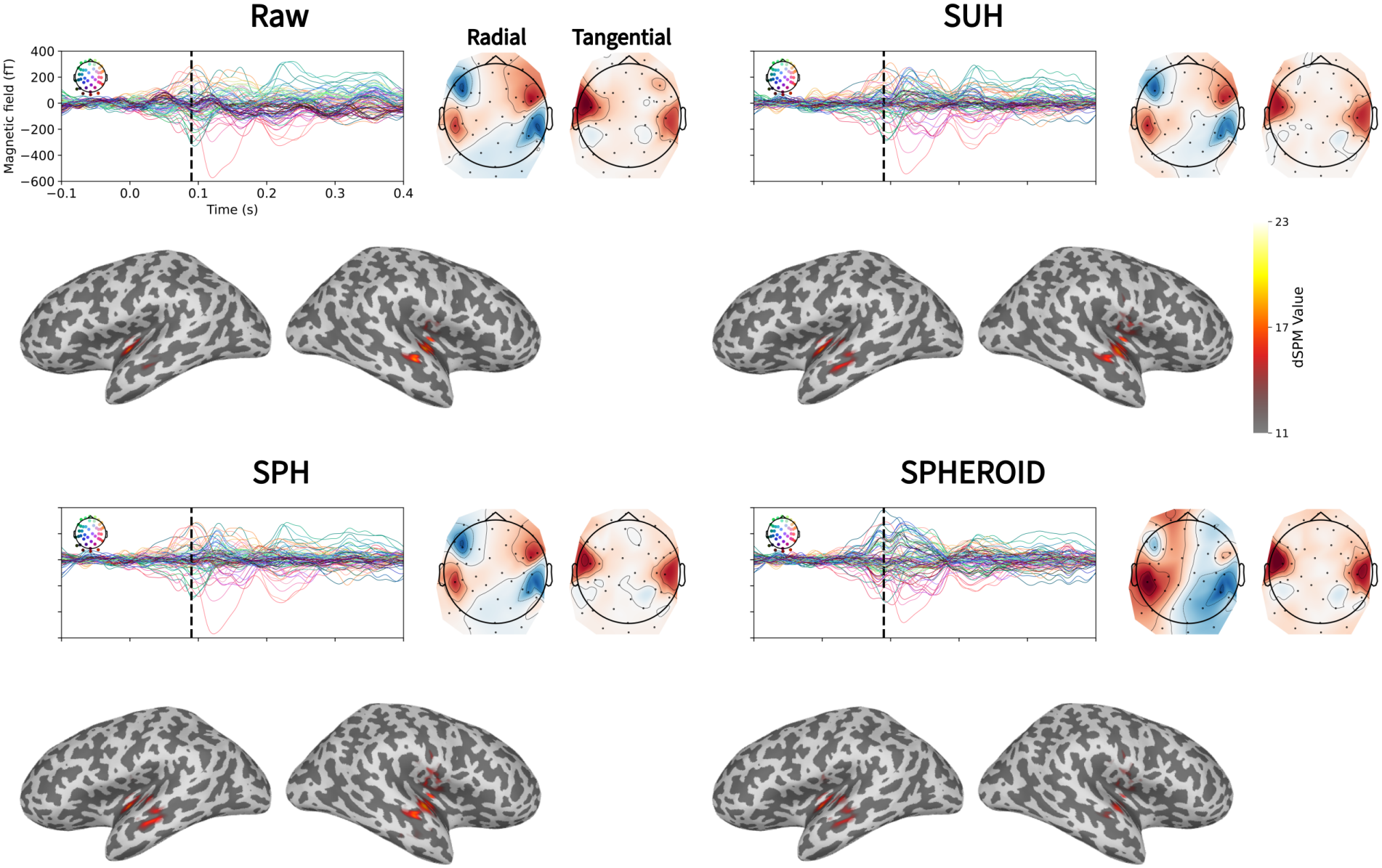
The evoked responses to auditory stimulation and their source estimates of the UCL OPM-MEG dataset. The results are shown for minimally processed data (raw) and for data that were SSS-filtered using different internal basis functions (SUH, SPH and Spheroid). Butterfly plots show the evoked responses across the sensors, while the topographic plots show the field patterns for radial and tangential OPM sensors at the time instant highlighted with a vertical line in the butterfly plot (*t* = 90 ms after stimulus onset). The source estimates of the evoked responses at the indicated time instant are also shown. The colorbar scales for the evoked responses and the source estimates are shared across the four panels.

Fig. 11 show the maximum dSPM values across the left and right transversetemporal parcels. For the right transversetemporal parcel, the dSPM values obtained with Spheroid-processed data are less than those obtained with minimally processed data or SUH- or SPH-filtered data. For the left transversetemporal parcel, dSPM values across SUH, SPH and Spheroid are similar while those obtained with minimimally processed data are smaller.

**Figure 11:**
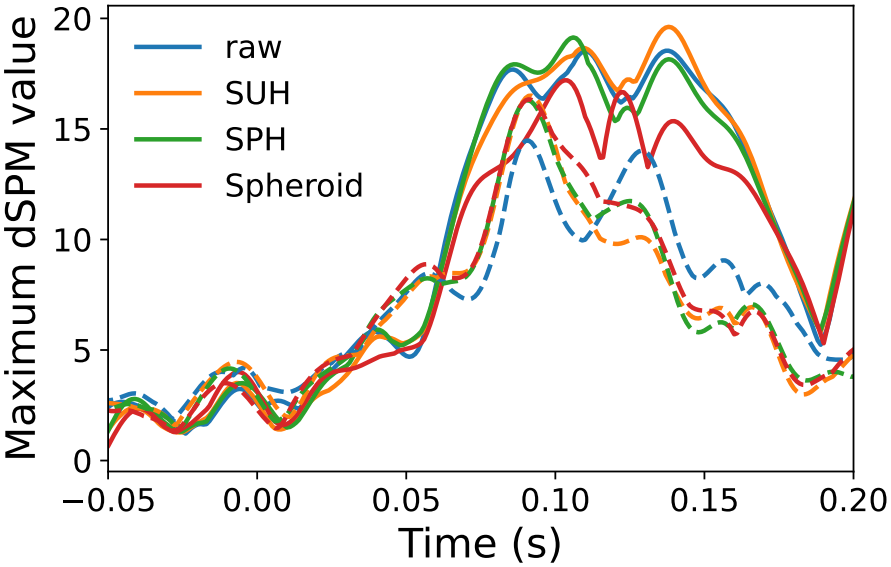
Maximum dSPM values as a function of time within cortical parcels for the UCL-OPM data. Sources were estimated using dSPM for data that was minimally preprocessed (raw) or SSS-filtered using SUH, SPH or Spheroid internal basis functions. The maximum dSPM values at the right (solid lines) and left (dashed lines) transversetemporal parcels are shown.

## 5. Discussion

We presented a novel way to construct the internal basis for the SSS operator that is applied in MEG interference rejection. Our method is based on the surface harmonics (SUH) representation of the magnetic field introduced by Mäkinen et al. (2020). The method generalizes the previously used spherical (SPH) and spheroidal (Taulu and Kajola, 2005; Tierney et al., 2024) basis function representations to those that can be generated using any surface that encloses the neural sources. This is an advantage for OPM-based MEG where the sensors are typically placed close to the scalp surface and it may be difficult to fit a sphere or a spheroid that encapsulates all the sources and does not intersect the OPM array.

In simulations, SUH yielded the best overall results. The condition numbers of the SSS operators constructed with different methods with the same component numbers were the lowest for SUH. The singular values of the SSS operator constructed using SUH decayed the slowest. SUH also generally gave the smallest correlations between the internal and external subspaces of the SSS operator. The spatial distributions of number of components required to represent a field pattern with a 0.95 correlation with the original field (*N*_95_) showed differences in SUH, SPH and Spheroid. Generally, SUH can present sources better than SPH and Spheroid with the following two exceptions. First, SPH can represent temporal sources better than SUH. Second, Spheroid can present some frontal and posterior sources better than SUH. However, for triaxial OPMs, SUH gives a better presentation than Spheroid for most of the cortical sources. On average, SUH needed fewer components to represent cortical sources than SPH and Spheroid. Cerebellar sources showed the highest variability across the methods. For normal-component measuring OPM and SQUID sensors, SUH and SPH were on par while generally Spheroid was better than SUH representing cerebellar sources. However, for triaxial sensors and superficial cerebellar sources, SUH clearly gave better representations than SPH or Spheroid.

The conditioning of the SSS operator and *N*_95_ quantify partly separate things. The condition number is only function of the sensor array and the assumed basis functions, while *N*_95_ quantifies the compactness of the magnetic-field representations of the sources. SUH yielded both lower condition numbers and, overall, more compact source representations (lower *N*_95_). This means that with SUH less components are potentially needed to construct the SSS operator while simultaneously it is easier to invert it.

The simulations also showed the well-known benefits of triaxial OPM sensor arrays in MEG interference rejection as compared to single-axis radial OPM arrays (Tierney et al., 2022; Brookes et al., 2021). These benefits were clearly seen regardless of the method to construct the internal basis for the SSS operator. Triaxial OPMs gave about 30 times smaller SSS operator condition numbers than radial OPM arrays. These benefits were also clearly seen in the cosine similarities between the internal and external bases of the SSS operator. For nOPM and mSQUID, cosine similarities were very close to unity regardless of the method: the median values (with ranges) for SPH were 0.9994 (0.9931–1.0) and 0.9998 (0.9981–1.0), for nOPM and mSQUID, respectively. In contrast, for triOPM they were around 0.3 (0.0685–0.9708). These numbers correspond to median (range) subspace angles of 2.0^*°*^ (0.17^*°*^–6.72^*°*^), 1.2^*°*^ (0.15^*°*^–3.5^*°*^) and 72.3^*°*^ (13.9^*°*^–86.1^*°*^) for nOPM, mSQUID and triOPM, respectively. We used only the magnetometers of the SQUID-MEG system; these subspace similarities as well as the condition numbers of the SQUID-MEG system can be further improved by incorporating the 204 planar gradiometers of the system into the analysis (McPherson et al., 2025). The reported simulated values and also the analysis of the MNE-sample data therefore underestimate the performance of the SQUID-MEG system. We chose not to include the gradiometers due to the following reasons. First, we find it conceptually difficult to combine the data from magnetometers and planar gradiometers into a single signal vector as their units are different (fT vs. fT/cm). Second, we wanted to compare the proposed SUH method to SPH and Spheroid methods and for this we deemed that the usage of magnetometers was sufficient.

For OPM- and SQUID-MEG data, the results given by SUH, SPH or Spheroid or even the minimally preprocessed data were similar. This demonstrates two things. First, the SUH method can be straightforwardly used with recorded MEG data. Second, while the methods yield different results in simulations, the differences in methods may be small when used with real data. This may be due to the fact that the quality and signal-to-noise ratio of the data may be limited by other experimental factors like head movements, calibration and coregistration uncertainties rather than by the choices of data-preprocessing algorithms.

We used the inner-skull surface to generate the SUH functions. However, any surface could be applied. We also experimented with the participants’ head surfaces, but their performance was poorer than those of the inner-skull surfaces. The surfaces we used were based on the participant’s MRI images, but it would be interesting to investigate the use of other more general surfaces, for example, those based on template MRIs (Rhodes et al., 2025). This would facilitate the application of the SUH method for cases where the participant’s MRI images are not available. As any surface can be used, the method should generalize to other biomagnetic imaging modalities such as magnetocardiography (Fenici et al., 2005; Morales et al., 2017), -spinography (Sumiya et al., 2017; Mardell et al., 2024), and -myography (Cohen and Givler, 1972; Noury et al., 2025).

The different field representations (SUH, SPH, and Spheroid) differ in the amount of a priori information that is needed. The SPH representation requires the least amount of a priori information: only the coordinates of the sphere origin in the sensor-array coordinate system. Spheroidal approach is slightly more complex requiring, in addition to the origin, the definitions of major and minor axes and the corresponding radii. SUH approach requires most likely the most amount of a priori information depending on the surface that is used. For example, if the inner-skull surface is used, it needs to be segmented from the MR images and coregistered with the sensor-array geometry. This can also be seen as an advantage of the SUH-based method. Instead of relying on fitting spheres and spheroids to the measurement geometry (which can be complicated and the fits can be made in different ways, i.e., they are nonunique), the SUH method relies solely on the geometry obtained from standard coregistration and forward modeling pipelines of MEG and does not require any additional fitting.

We conclude the discussion by raising an important point on how SSS is currently applied in MEG. We presented our analysis of the SUH method similarly to what has been done in the past research but we do not necessarily think that this is the correct way. The SUH method is very close to typical forward and inverse modeling applied in MEG because of the following reasons. First, the SUH surface was obtained as the innermost layer of the three-layer BEM model used in the forward model. Second, the SUH coefficients are the stream-function coefficients of the total current on the surface. In other words, the SUH coefficients already give a source estimate in the form of the total current on the surface. We stress that this is not a property of only the SUH method but applies to spherical and spheroidal methods as well as they give the total current on the fitted sphere and the spheroid, respectively. This means that sources are estimated twice when SSS is applied before actual source estimation: the total surface current is first estimated using which the data is reconstructed and the sources are estimated again with another method. This also means that regularization is applied twice. The SSS coefficients are typically estimated with a pseudoinverse, which corresponds to least-squares estimation as there are more sensors than coefficients; the truncation of the pseudoinverse to a specific component number corresponds to regularization. However, the SSS coefficients could also be estimated with explicit regularization (McPherson et al., 2026). In principle, the coefficients could be estimated in any way, for example with regularized minimum-norm estimate commonly applied in MEG source estimation (assuming more SSS coefficients would be estimated than there are sensors). Altogether, this is a complicated issue and we would like to raise an awareness of it in the community and encourage discussion on how to address it.

## 6. Conclusions

We presented a novel way to construct the internal basis for the signal-space separation (SSS) method that is commonly applied in MEG interference rejection. We use the surface harmonics (SUHs) that generalize the vector-spherical-harmonics (SPH) or the spheroidal-harmonics (Spheroid) representations of the magnetic field to any surface. Using simulations in a realistic geometry, SUH method showed better SSS operator conditioning than SPH and Spheroid, and also had, on average, more compact representation of the neuromagnetic field. It was straightforwarded to apply SUH method with MEG data. Altogether, SUH method relaxes the geometrical constraints of the spherical and spheroidal harmonics with potential for improved interference rejection in any biomagnetic modality.

## Declaration of the use of AI

AI was used to check spelling and grammar as well as to reword small text segments.

## Data and code availability

The datasets used in this study are openly available through the MNE-Python software. The analysis scripts and simulation code are available in the GitHub repository at https://github.com/jiivana/SUHSSS.

## Author contributions

*Conceptualization*: OK, RZ, AJM and JI. *Formal analysis*: OK and JI. *Funding acquisition*: JI. *Investigation*: OK, EL and JI. *Methodology* : OK and JI. *Project administration*: JI. *Software*: OK, EL, RZ, AJM and JI. *Supervision*: JI. *Visualization*: OK, EL and JI. *Writing – Original Draft Preparation*: JI. *Writing – Review and Editing* : OK, EL, RZ, AJM and JI.

## Acknowledgements

This work was supported by the Instrumentarium Science Foundation under award number 250008, the Research Council of Finland (368388) and the National Institute of Neurological Disorders and Stroke of the National Institutes of Health (R01NS104585).

This paper describes objective technical results and analysis. Any subjective views or opinions that might be expressed in the paper do not necessarily represent the views of the National Institutes of Health, or the other funding agencies. The content is solely the responsibility of the author.

## Appendix A. Relation between the surface-harmonics and vector-spherical-harmonics representation of the magnetic field

The surface-harmonics representation is a generalization of the SPH decomposition of the magnetic field (5) to any surface. It can be related to the SPH decomposition on a sphere as follows. Eq. (8), representing the eigenvalue equation of the negative surface Laplacian, generalizes the spatial-frequency basis to any closed surface. On the unit sphere, the eigenfunctions are the spherical harmonics *v*_*lm*_ = *Y*_*lm*_(*θ, ϕ*), whose spatial frequency *k* is related to the spherical harmonics degree *l* by *k*^2^ = *l*(*l* + 1). On the unit sphere the spatial-frequency basis is degenerate as many eigenfunctions *Y*_*lm*_(*θ, ϕ*) share the same eigenvalue: each spherical harmonics degree *l* related to the corresponding spatial frequency corresponds to 2*l* + 1 phase components characterized by the order *m* of the spherical harmonics.

On the unit sphere, the harmonic stream function basis is thereby *ψ*(*θ, ϕ*) = Σ _*lm*_ *a*_*lm*_*Y*_*lm*_(*θ, ϕ*) and its magnetic potential can be computed using the stream-function approach as (Mäkinen et al., 2020)

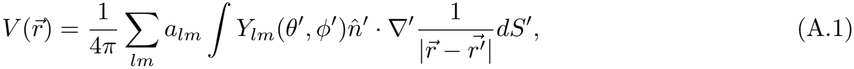

where the surface integral is taken over the unit sphere. Using the expansion

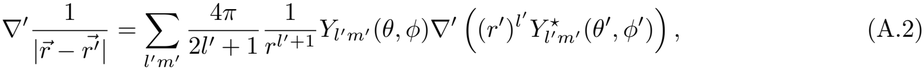

whose dot product with 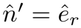 is

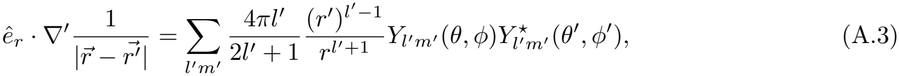

simplifies the scalar potential of Eq. (A.1) into

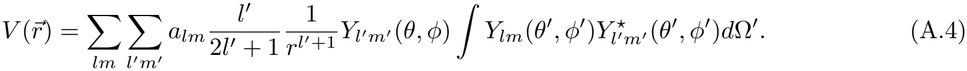

In Eq. (A.4), the substitution *r*^*′*^ = 1 has been made as the integral is evaluated on the unit sphere. As the spherical harmonics are orthonormal with respect to integration over the unit sphere, the equation can be further simplified into

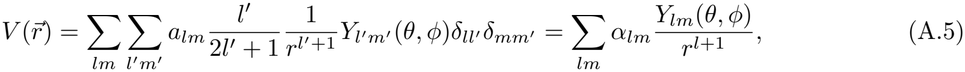

where is 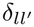 is the Kronecker delta and we have defined *α*_*lm*_ = *a*_*lm*_*l/*(2*l* + 1). For a spherical geometry, the surface-harmonics decomposition gives the spherical-harmonics decomposition of the magnetic potential of Eq. (5).

